# Apelin receptor is required for normal Schlemm’s canal development

**DOI:** 10.64898/2026.12.09.772684

**Authors:** Abdul Hannan, Joshua B. Ramkissoon, Roshnni Rajkumar, Violet Bupp-Chickering, Wylie Dodson, Chi Zhang, Haeyn Lim, Emily Richters, Christa Montgomery, Simon W. M. John, Revathi Balasubramanian

## Abstract

Abnormal development of the trabecular meshwork (TM) and Schlemm’s canal (SC) is a major finding in primary pediatric glaucoma. The SC and the TM are critical regulators of aqueous humor outflow and intraocular pressure (IOP). Young patients with hypoplastic SC and TM exhibit elevated IOP and, subsequently, glaucomatous neurodegeneration if untreated. The SC is a hybrid vessel of a blood vascular origin but later in development acquires a dominant lymphatic identity. The molecular drivers of SC development are not completely known. Previously, our single-cell RNA sequencing of SC development reported that Apelin receptor (*Aplnr*) was highly expressed in the developing SC. In this brief report, we show that *Aplnr* is crucial for SC development. Using a conditional knock-out mouse model of *Aplnr*, we show that loss of *Aplnr* results in a significant decrease in SC volume, an increase in anterior chamber depth leading to buphthalmia, and elevation in intraocular pressure. Taken together, we conclude that *Aplnr* is required for SC development and function, making it a viable candidate gene and novel target for developmental forms of glaucoma.

## Introduction

Glaucoma, a disease that causes optic nerve damage, is one of the leading causes of blindness worldwide. Elevated intraocular pressure (IOP) is a major risk factor for glaucoma. IOP is regulated by the outflow of aqueous humor via the trabecular meshwork (TM) and Schlemm’s canal (SC), located at the iridocorneal angle in the anterior segment of the eye. In primary developmental glaucoma, aberrant development of the SC and TM can lead to impaired drainage and a buildup of aqueous humor, resulting in buphthalmic eyes, elevated IOP, and glaucomatous neurodegeneration (Tawara and Inomata, 1981; Gould and John, 2002).

The SC is a unique endothelial-lined vessel that has both lymphatic and vascular characteristics (Balasubramanian *et al*., 2024, 2026). The SC is formed via a unique process called canalogenesis (Kizhatil *et al*., 2014). Canalogenesis, like angiogenesis, starts with the sprouting of tip cells from two distinct limbal vascular beds around postnatal day 1 or 2 (P1 or P2). The tip cells lead vascular sprouts that extend into an intermediate zone between the two vascular beds. Tip cells then interact with one another within this zone to form clusters of cells, which eventually give rise to the SC (Aspelund *et al*., 2014; Kizhatil *et al*., 2014; Kim *et al*., 2017). The exact mechanism by which these various SC developmental processes occur, and the specific signaling molecules involved, have yet to be understood.

APELIN (APLN) is a peptide growth factor that is necessary for angiogenesis and normal vascular development, particularly in the retina and intersegmental vessels of the liver (Cox *et al*., 2006; Kojima and Quertermous, 2008). *Apln*-null mice have delayed retinal vascular growth during early developmental stages (Kasai *et al*., 2008). Studies of zebrafish lymphatic development showed that apelin promotes AKT activity independently of VEGF-C/VEGFR3 signaling, which also activates AKT. Reduced apelin signaling decreased AKT phosphorylation without affecting ERK phosphorylation in cultured human lymphatic endothelial cells, and impaired parachordal vessel formation and reduced lymphatic endothelial cell numbers in zebrafish embryos (Kim *et al*., 2014). Recently, we used single-cell RNA sequencing (scRNA-seq) to study the dynamics of gene expression in the SC and TM throughout their development (Balasubramanian *et al*., 2026). We identified for the first time that apelin signaling is active during SC development. In particular, we saw upregulated expression of *Aplnr*, the apelin receptor gene, during critical stages of SC development. Given the importance of apelin signaling in angiogenesis and lymphangiogenesis, SC’s combined lymphatic and blood vascular identity, and *Aplnr’s* high expression during early SC development, we chose to functionally explore the role of *Aplnr* in SC development.

## Materials and methods

### Mice

All animals used in this study are on the C57BL/6J background. Animals were handled according to institutional animal care and use committee (IACUC) protocols approved and monitored by Columbia Medical Center. All mice were housed in a temperature-controlled barrier facility. Food and water were provided *ad libitum*. Mouse lines used in this study include *Tie2*-Cre (JAX Strain #:008863; Kisanuki *et al*., 2001), and *Aplnr*^*flox*^ (Parikh *et al*., 2018). *Aplnr*^*flox*^ mice were generously shared by Dr. Berfin Azizoglu (originally from Dr. Thomas Quertermous). *Tie2*-Cre and *Aplnr*^*flox*^ mice were crossed to generate *Tie2*-Cre; *Aplnr*^*flox/flox*^ (*Aplnr*-CKO) mice to conditionally delete *Aplnr*. Both male and female mice were used in the study.

### Genotyping

Ear, toe, or tail clippings were obtained from mice, and DNA was extracted by boiling the samples in 200 µl of 50 mM NaOH for 30 minutes. 10 µl of Tris-HCl was added to neutralize the pH. The genotypes of all animals were confirmed using allele-specific PCR protocols. Primers used for Cre were 5’-ATTTGCCTGCATTACCGGTCGAT-3’ (forward) and 5’-ATCAACGTTTTCTTTTCGGATCC-3’ (reverse). Primers used to genotype *Aplnr*^*flox*^ mice were 5’-CTGTCCAAAGCGTCCTCATT-3’ (forward) and 5’-CCCATTGTTATGTGGTTTCC-3’ (reverse) (Parikh *et al*., 2018).

### Anterior segment dissection

Animals were euthanized via cervical dislocation and eyes were enucleated immediately. Eyes were fixed in a 4% paraformaldehyde (PFA) solution for 30 minutes at room temperature, then in 0.4% PFA overnight at 4°C. The anterior segment of the eye was isolated by cutting between the limbus and the sclera, under a dissection microscope. The lens, iris, and any remaining retinal tissue were removed, leaving behind the anterior eye cup with ciliary body and aqueous humor drainage tissues intact. Similarly, posterior eye cups were isolated by cutting at the limbal plane under a dissection microscope. The retinal pigment epithelium was removed, leaving behind a retinal cup. Following immunohistochemistry (described below), four centripetal cuts were made to the anterior and retina cups, which were then mounted onto slides for imaging.

### Immunohistochemistry

Immunohistochemistry (IHC) for anterior segment eye cups was performed as described in (Kizhatil *et al*., 2014). Briefly, anterior segment eye cups were blocked and permeabilized in 3% BSA+1% Triton X-100 in 1x PBS for 1 hour at room temperature, then incubated with primary antibodies in this blocking buffer for 2 days at 4°C with rocking. After three PBS washes (3hr total), species-specific Alexa Fluor secondary antibodies (488, 594, or 647; 1:1000; Life Technologies) and DAPI (in blocking buffer) were added to the anterior segment eye cups and incubated at 4°C overnight. Following a final three-wash PBS rinse, eye cups were whole-mounted on slides with Fluoromount. Retinal cups were blocked in 5% Donkey Serum+0.5% Triton X-100 in 1x PBS for 4 hours at room temperature, then incubated with primary antibody in this blocking buffer overnight at 4°C with rocking. Following 5 washes (40 min each) with 0.5% Triton-X100 in 1x PBS (wash buffer), secondary antibody and DAPI (in blocking buffer) were added to the retinas and incubated at 4°C overnight. Following 5 washes in wash-buffer at room temperature, retinas were mounted on slides with Fluoromount.

Antibodies used for IHC were PECAM1/CD31 (#550274, BD Biosciences), VECAD (#AF1002, R&D systems), APJ/APLNR (#20341-1-AP, ProteinTech), and RPBMS (#NBP2-20112, Novus Biologicals).

### Imaging

All anterior segment tissues were imaged at 40x magnification using an SP8 confocal microscope (Leica). For each image, the microscope was positioned and programmed to moved down along the Z-axis and capture successive overlapping images, encompassing the entire limbus (vascular bed, blood vessels, lymphatics, SC, and collector channels). For each eye, 4-6 images were acquired from different regions of SC. Images from both WT and mutant animals were scored blindly as mild, moderate, or severe.

Imaris was used to create 3D renderings from the captured Z-stack images. The ‘3D crop’ Imaris feature was used to crop along the Z-axis to visualize the SC (and other vascular tissue that occupied the same planes). The ‘create surface’ feature was used to further isolate the SC. Imaris allows manual tracing of the bounds of the SC on each plane (corresponding to one image of the Z-stack taken by the confocal microscope). The overlaying traced boundaries are then processed by the software and turned into a clipping mask that specifically encompasses the SC. SC volumes were then determined by measuring the volume of the clipping mask in Imaris. The SC volume we measured reflects the combined dimensions of the inner wall, the canal lumen, and the outer wall. Colors were altered using the ‘display adjustment’ feature to maintain consistency and improve visibility of the resulting images.

Whole-mounts of retina were imaged at 10X magnification using a Keyence microscope stitched over 35 individual panels (7X5) covering the entire retina and processed in Imaris to alter color and improve visibility of images.

### IOP measurements

IOP was measured in mice (4-7 months) anesthetized with an intraperitoneal injection containing a mixture of ketamine (100 mg/kg; Covetrus) and xylazine (2.5 mg/kg; Covetrus) administered based on body weight. Measurements were obtained immediately after loss of consciousness using a handheld rebound tonometer (iCare) and in line with recommendations by (McDowell *et al*., 2022). The anesthetized mice were placed stomach-down on a laboratory scissor jack and gently held in place with one hand (while taking care not to scruff the mouse or lift the head). The tonometer was held up to the mouse’s eye so that its probe could make brief contact with the cornea at a 90º angle. 12 WT eyes (5 female, 7 male) and 16 *Aplnr-*CKO eyes (9 female, 7 male) were used for IOP measurements. 3 readings from each eye were averaged.

### Slit-lamp and SD-OCT

Anterior chamber depth was imaged using a camera mounted on a hand-held slit lamp (Keeler). Conscious mice were held up to the slit lamp to illuminate the anterior chamber, and images were captured with a camera attachment. Anterior chamber B-scans were acquired by spectral domain optical coherence tomography (SD-OCT, Bioptigen) using a 10mm telecentric lens with 3 or 6mm radial scans, and their depth was measured with a built-in caliper. 6 WT eyes and 6 *Aplnr-*CKO eyes were analyzed with all mice being between 6 and 9 months of age.

### Data analysis

Statistical analysis for IOP and SC volume measurements was performed using R. In both the IOP and SC volume analyses, each group was compared by Welch’s t-test, which does not assume equal variance between groups.

## Results

### Loss of *Aplnr* results in a significantly hypomorphic SC

*Aplnr* mRNA is expressed at high levels in vascular progenitors that give rise to SC. *Aplnr* expression increases progressively in the developing SC lineage, peaking at P10, and then declines as SCs differentiate and mature (Figure S1A, Balasubramanian *et al*., 2026). We tested if *Aplnr* is important for SC development using the *Aplnr*-CKO mice. *Tie2/Tek* is an endothelial cell-specific gene that is expressed early on in vascular progenitors (Kisanuki *et al*., 2001) that are precursors to SC development. *Tie2* is also robustly expressed in the SC. *Tie2*-Cre does not cause a phenotype on its own. Both *Tie2*-Cre-only and no-Cre mice were generated and used as wild-type (WT) controls (Figure 1A). We show APLNR expression in SC cells and lack of APLNR in *Aplnr*-CKO SC at postnatal day 6 (P6) (Figure 1B). We analyzed SC morphology at P30. In *Aplnr-*CKO mice we observed a hypomorphic SC with variability noted within and between samples (n=6). The severity in SC abnormalities was regionally scored as normal/mild, moderate, or severe within the eye and across eyes (Figure 1C, S1B). A quantification of SC volume shows its significant reduction in *Aplnr*-CKO eyes (Figure 1D). Since *Aplnr* plays an important role in angiogenesis and SC originates from the limbal vascular plexus, we also imaged and analyzed the limbal vessels and found an altered vascular bed in the *Aplnr*-CKO mouse line (Figure S1C,D). Collectively, these data suggest that *Aplnr* plays an important role in the early stages of SC development.

**Figure 1.**
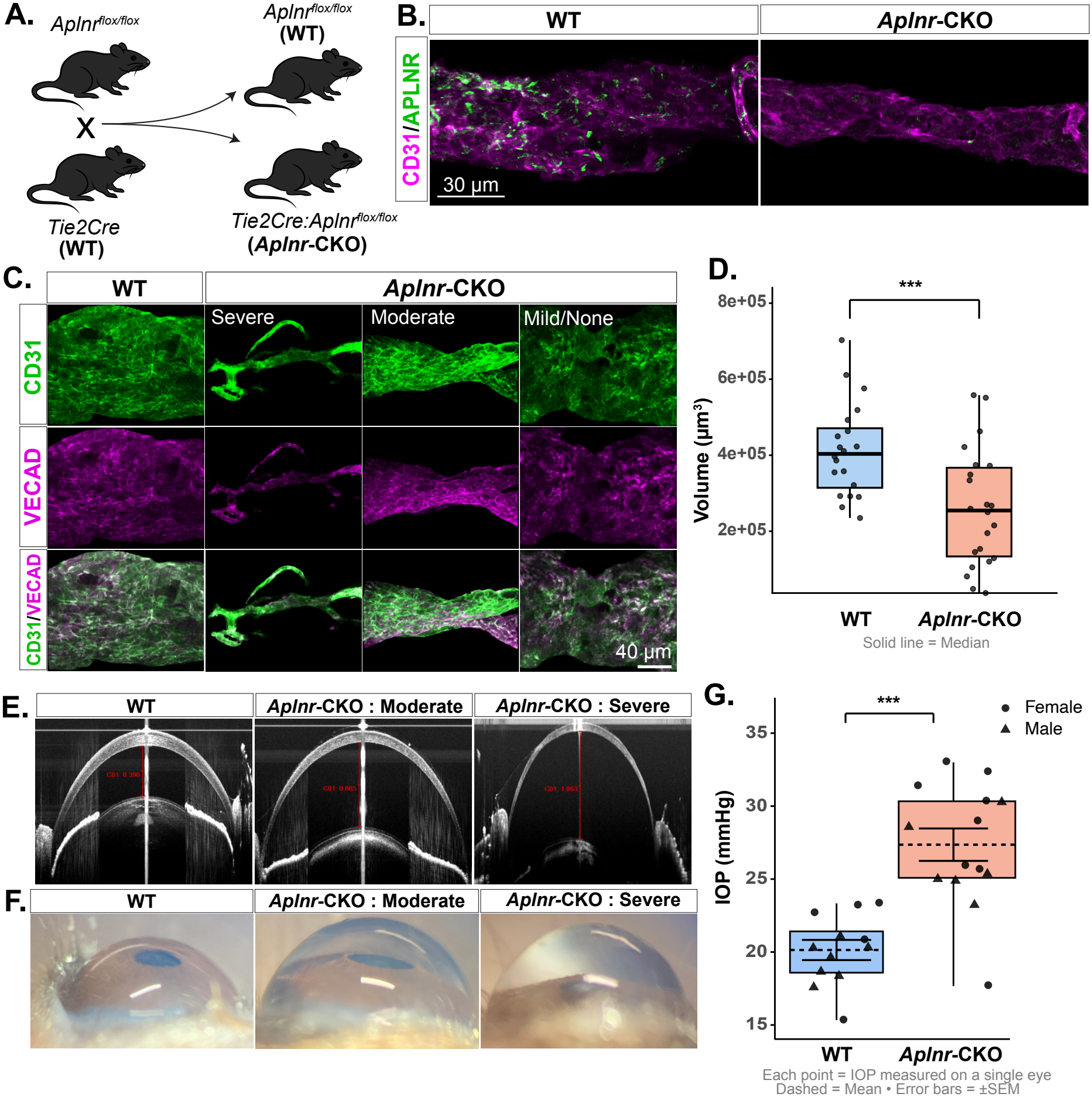
**A**. Schematic of generation and use of WT and *Aplnr* CKO mice. **B**. APLNR and CD31 expression in the developing SC at P6 in WT and *Aplnr* CKO mice. **C**. CD31 (PECAM1) and VECAD (CDH5) staining in WT and *Aplnr* CKO SC. **D**. Quantification of WT and *Aplnr* CKO SC volume, *** = p-value<0.001. **E**. SD-OCT imaging of anterior segment in WT, *Aplnr* CKO moderate and *Aplnr* CKO severe eyes. Red line marks the distance between the cornea and lens. **F**. Slit-lamp imaging of WT, *Aplnr* CKO moderate and *Aplnr* CKO severe eyes. **G**. IOP measurements in WT and *Aplnr* CKO eyes (4-7 months of age) *** = p-value<0.001.

### Loss of *Aplnr* results in increased anterior chamber depth, elevated IOP, and reduction in retinal ganglion cells

To understand the impact of a hypomorphic SC on the anterior chamber and IOP, we used SD-OCT and slit-lamp imaging to visualize the anterior chamber in mice between the ages of 6-9 months. SD-OCT displays a clear increase in anterior chamber depth in 6-9 month-old *Aplnr-*CKO mice compared to WT (Figure 1E), which was additionally visualized by slit-lamp imaging (Figure 1F). We measured IOP on mice of both sexes between 6-9 months and found a significant increase in IOP in the *Aplnr-*CKO mouse line compared to WT mice (Figure 1G) and a significant loss of retinal ganglion cells (Figure S1E).

## Discussion

The APLN-APLNR signaling axis has been shown to play a role in angiogenesis: loss of this signal results in defective tip cell morphology and a severe reduction in the sprouting of new blood vessels (Helker *et al*., 2020). It has previously been demonstrated that SC originates from the vascular bed, where the leading, protruding tip cell signals to the trailing stalk cells. It is likely that the phenotype we observe results from altered APLN-APLNR signaling between tip and stalk cells in the developing SC, with APLN secreted by the tip cell driving SC formation in a manner similar to its role in angiogenesis. Further work is needed to determine the precise mechanism of action. Additionally, because IOP and AC measurements were primarily performed in mice >6 months of age, and SC alterations appear to emerge earlier, additional experiments are needed to understand the timeline for onset of IOP elevation. Finally, male mice showed a trend toward lower IOP than females, though a larger study is needed to determine whether this reflects a true sex-based difference.

*Tie2* is expressed very early in development in both SC and the blood vasculature, allowing us to examine the effects of *Aplnr* knockout from an early developmental stage. *Tie2-*Cre drives efficient deletion of *Aplnr* in the developing SC, and it has been used previously to achieve high-efficiency *Aplnr* deletion in other systems (Sharma et al., 2017). Accordingly, we attribute the observed variability in SC morphology to compensatory factors rather than to incomplete recombination. Because *Tie2* is not SC-specific, it remains unclear whether the SC alterations observed in *Aplnr*-CKO mice arise directly from *Aplnr* deletion within SC itself, or are a secondary effect of deletion in the surrounding vasculature. An SC-specific Cre line would help distinguish between these possibilities. An inducible, SC-specific Cre would further allow the effects of *Aplnr* knockout to be examined at defined time points.

Finally, we observed a marked loss of retinal ganglion cells in *Aplnr* CKO mice. Given that *Aplnr* (and *Tie2*) is also expressed in the retinal vasculature, it remains unclear whether retinal ganglion cell loss results from alterations in the local retinal microenvironment, elevated IOP or a combination of both. The wedge-shaped pattern of retinal ganglion cell loss seen in *Aplnr* CKO mice is consistent with focal degeneration of retinal nerve fiber bundles, a characteristic feature of glaucomatous damage. Future studies involving SC-specific deletion of *Aplnr* will distinguish the effects of impaired aqueous humor outflow and elevated IOP from those arising from *Aplnr* deletion in the retinal vasculature. Currently, the precise contribution of elevated IOP to the retinal ganglion cell phenotype *Aplnr* CKO remains to be established.

## Funding, Acknowledgements, and Disclosures

This project was supported by National Eye Institute (NEI) grant R01EY037799 (RB), Research to Prevent Blindness Career Development Award (RB) BrightFocus Foundation National Glaucoma Research Award G2026002S (RB), BrightFocus Foundation grant CG2020004 (SJ), The Glaucoma Foundation (RB, SJ), Glaucoma Research Foundation ShafGrnt2024BalaReva (RB), Knights Templar Eye Foundation (AH), the Precision Medicine Initiative at Columbia University (SJ), the New York Fund for Innovation in Research and Scientific Talent NYFIRST – EMPIRE CU19-2660 (SJ), Unrestricted departmental award from RPB to Columbia University, Core grant support: P30EY019007 and S10OD028637 (Columbia University), and start-up funds from Columbia University (RB, SJ). The authors thank Drs. Jin Zhao and Hilal Mir (Department of Ophthalmology, Columbia University Medical Center) for assistance with SD-OCT. The content is solely the responsibility of the authors and does not necessarily represent the official views of the National Institutes of Health. The authors declare that the research was conducted in the absence of any commercial or financial relationships that could be construed as a potential conflict of interest.

## Author contributions

A.H designed and performed experiments, analyzed data, wrote and edited the manuscript. J.B.R performed experiments, analyzed data, wrote and edited the manuscript. R.R performed experiments, analyzed data, wrote and edited the manuscript. V.B-C, W.D, C.Z, H.L performed experiments and edited the manuscript. E.R analyzed data and edited the manuscript. C.M assisted with laboratory and mouse colony management/maintenance, AC/IOP phenotyping, and edited the manuscript. S.W.M.J provided scientific advice and research resources, contributed to interpretation of data, reviewed and edited the manuscript, and obtained funding. R.B conceived the project, designed experiments, analyzed and interpreted data, wrote the manuscript, and sought and obtained funding.

## Figures

**Figure S1.**
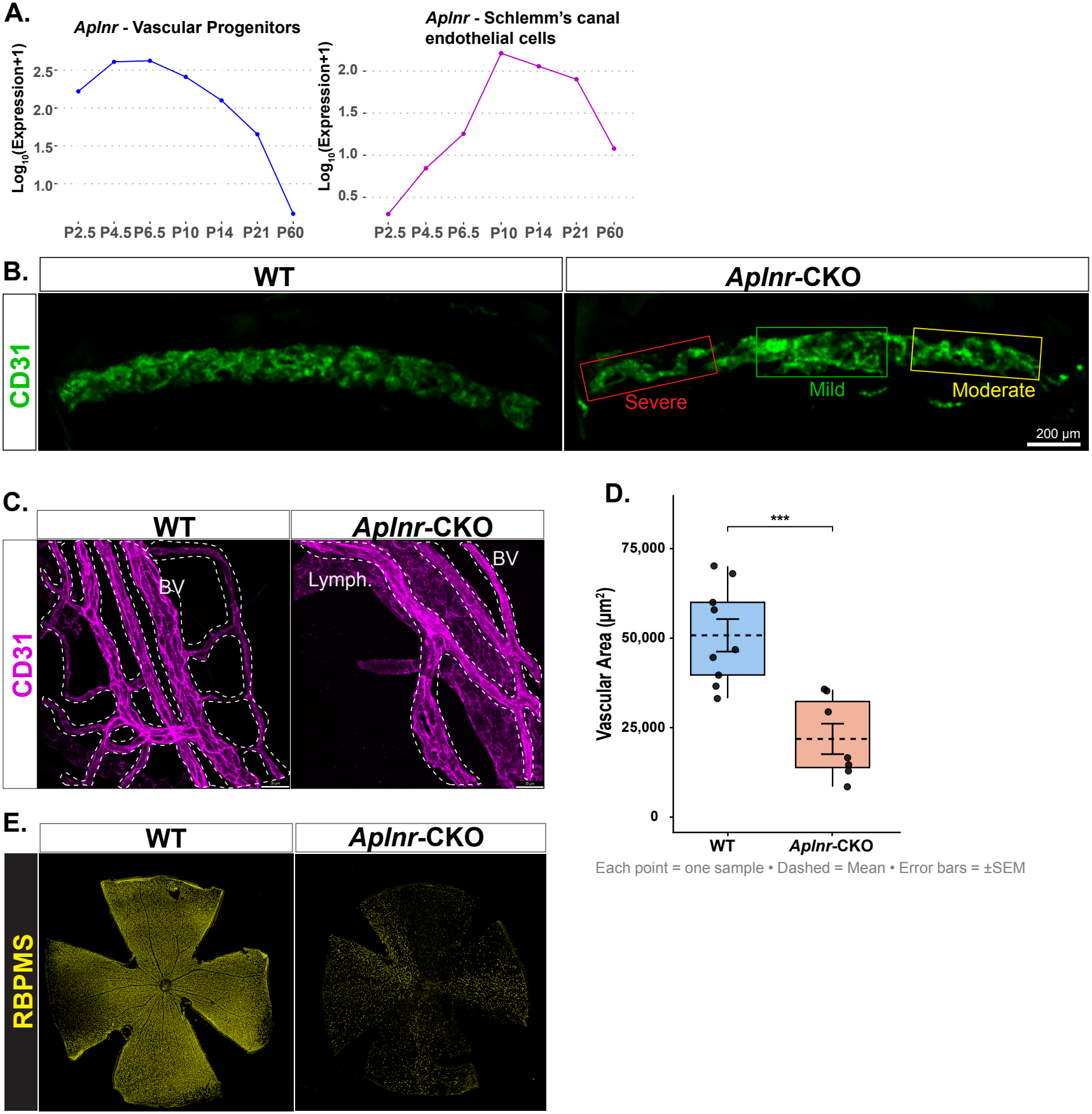
**A**. *Aplnr* mRNA expression levels in vascular progenitors and developing Schlemm’s canal endothelial cells from previously published (Balasubramanian *et al*., 2026) data at profiled postnatal (P) time points P2.5 – P60. **B**. CD31 staining in SC in one quadrant of WT and *Aplnr* CKO eyes with mild, moderate, and severe SC aberrations marked by red, yellow, and green boxes respectively. **C**. CD31 staining in the vascular plexus (marked by white dotted lines) in WT and *Aplnr* CKO eyes. BV: Blood vessels, Lymph: Lymphatic D. Quantification of BV area in WT And Aplnr CKO eyes. **E**. RBPMS staining in WT and *Aplnr* CKO retina marking retinal ganglion cells.

